# Facilitation and adaptation during odor repetition on the seconds timescale

**DOI:** 10.64898/2026.12.22.776147

**Authors:** Maria Grazia Fioriello, Ian F. Chapman, Michele Dibattista, Kevin A. Bolding

## Abstract

In natural environments, odors are often encountered repeatedly at short intervals. Adaptation of peripheral odorant receptor neuron (ORN) responses is well documented during short-timescale repetition and may support sensitivity to odors that differ from ongoing background conditions. However, the timing of successive odor encounters also provides information about odor sources that may be valuable for navigation and other odor-guided behaviors. Repetition effects have been studied in early olfactory processing stages, but less is known about their consequences in central olfactory structures, particularly in awake animals. To characterize the impact of repeated odor encounters over short timescales, we collected extracellular electrophysiological recordings from individual neurons in the olfactory bulb (OB) and piriform cortex (PCx) of awake, head-fixed mice. Adaptation was apparent in both structures and somewhat more prevalent in the OB than in PCx. However, both regions also exhibited facilitated responses at rates comparable to adapted responses, revealing heterogeneous effects of recent stimulus history on central olfactory activity. Individual OB and PCx neurons exhibited diverse temporal profiles of adaptation and facilitation, with some showing exponential recovery over a range of timescales and others exhibiting nonmonotonic changes in responsiveness. In PCx, adaptation was concentrated early in the odor response, whereas facilitation emerged later, producing a temporal organization that was less apparent in OB. This dynamic mixture of facilitation and adaptation produced a population representation of the interval between odor encounters that supports reliable decoding, with PCx outperforming OB in discriminating closely spaced intervals. Combined, these findings indicate that adaptation and facilitation are co-occurring features of central olfactory responses to repeated stimulation that could support computations for odor detection and navigation.

## Introduction

Olfactory processing takes place in dynamic environments where odor molecules emitted by a source repeatedly intersect with the nose during exploration. Because the intensity and probability of odor encounters vary systematically with distance to the source (Celani et al. 2014), computational models that integrate and compare encounters over time can extract location information across a wide range of spatial and temporal scales (Jayaram et al. 2022; Rigolli et al. 2022; Reddy et al. 2022; Rando et al. 2025). Consistent with this, animals integrate intermittent odor evidence over multiple sampling cycles and exploit the temporal history of odor encounters to navigate efficiently to odor sources (Khan et al. 2012; Findley et al. 2021; Gumaste et al. 2024; Jayakumar et al. 2025; Boero et al. 2026). Thus, neural circuits must maintain information about recent odor encounters across multiple timescales, but the contribution of central olfactory processing to these history-dependent computations remains incompletely understood.

Sustained odor stimulation creates a complementary computational challenge, as responses to persistent odors must be attenuated to maintain sensitivity to changes in the odor environment. Adaptation is the principal mechanism associated with this function, reducing perceptual sensitivity during prolonged odor exposure (Dalton 2000) and acting as a form of high-pass filtering that suppresses stable background odors while preserving responses to novel inputs (Kadohisa and Wilson 2006). At the sensory periphery, dissociated odorant receptor neurons (ORNs) exhibit robust adaptation during repeated stimulation that recovers over approximately 8 s (Kurahashi and Menini 1997). In OB slice recordings, ORN terminals display paired-pulse suppression recovering over a subsecond-to-several-seconds timescale (Murphy et al. 2004; Wachowiak et al. 2005). The relatively simple adaptation observed in reduced preparations gives way to a more complex pattern of results *in vivo*. Rapid repeated stimulation attenuates ORN responses in a frequency-dependent manner (Verhagen et al. 2007; Ghatpande and Reisert 2011), but mitral and tufted cells (M/T) responses are less strongly attenuated at comparable frequencies (Carey and Wachowiak 2011). During sustained odor presentation, repeated inhalation can produce both increases and decreases in M/T cell activity and in their glutamatergic input (Díaz-Quesada et al. 2018; Eiting and Wachowiak 2020; Moran et al. 2021). Odor pulses separated by longer 6 s intervals attenuate M/T cell responses during in vivo imaging in awake mice, more strongly than their ORN inputs (Storace and Cohen 2021; Subramanian et al. 2025). Thus, despite powerful adaptation measured in single ORNs in vitro, adaptation in vivo is incomplete; the magnitude of M/T cell output is reduced but information about odor presence remains available to downstream olfactory areas.

Much less is known about how higher-order olfactory circuits respond to odor repetition at short intervals. Repeated stimulation may simply reduce central sensitivity to the repeated odor, as observed in anesthetized piriform cortex (Wilson 1998, 2000) and during subsecond pulse repetition in awake PCx (Boero et al. 2026). Alternatively, repeated odor pulses may produce structured changes in OB and PCx activity that preserve information about recent odor history. To address this question, we performed in vivo extracellular recordings from neural populations in the OB and PCx of awake mice during repeated odor presentations separated by inter-pulse intervals ranging from 2 to 32 s. In both regions, repetition produced facilitation as well as adaptation, departing from the attenuation emphasized by prior work at each stage: in OB, facilitated and adapted responses were comparably prevalent at the shortest interval, and in PCx, facilitated responses emerged where previous studies have reported only adaptation. Population activity in both regions also retained information about the timing of preceding odor encounters. These findings demonstrate that repeated odor stimulation does not merely attenuate sensory responses but generates structured population dynamics that encode recent stimulus history across successive stages of the olfactory pathway.

## Results

### Short timescale repetition produces both adaptation and facilitation of central olfactory responses

To investigate how repeated odor pulses influence neural activity in the olfactory bulb (OB, 558 units from 22 sessions in 6 mice) and piriform cortex (PCx, 703 units from 8 sessions in 3 mice), we recorded extracellular spiking in head-fixed mice from 64-channel probes while delivering paired 2 s odor pulses separated by variable inter-pulse intervals (IPIs, **Fig. 1*A-C***). In each recording session, only one of four monomolecular odorants was presented at a 2% v/v liquid dilution. Three out of four stimuli (ethyl tiglate (ET), methyl valerate (MV), and isoamyl acetate (IA)) have been reported to produce adaptation of ORN and M/T cell activity when repeated at a 6 s IPI (Storace and Cohen 2021). Variable IPI presentations were preceded by 20 habituation trials to minimize any influence of odor novelty on responses during the variable IPI phase. The first odor pulse (P1) of each trial was preceded by a 40 s inter-trial interval. Unless otherwise indicated, analyses combined data from all four odorants.

**Figure 1.**
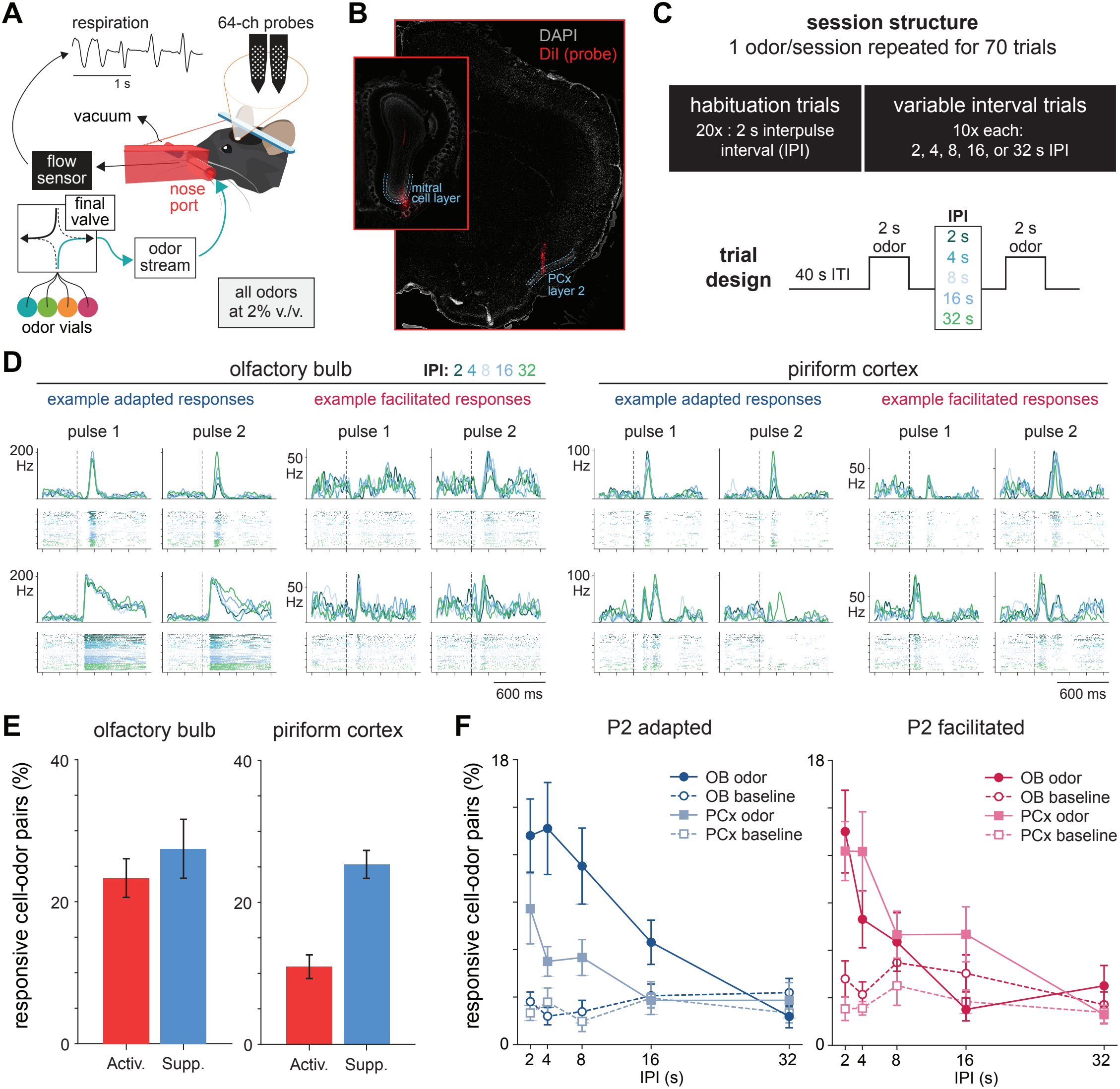
Experimental design and neural responses to paired odor pulses. **A**, Experimental electrophysiology setup. Odors were delivered to the nose port via final valve and respiration monitored by a flow sensor positioned across from the nose. Neural activity was recorded using 64-channel probes in the olfactory bulb (OB) and piriform cortex (PCx). ***B***, Histological sections showing probe placement in ventral OB and PCx layer 2. ***C***, Session and trial design. 20 habituation trials preceded paired-pulse trials with 2 s odor pulses separated by variable inter-pulse intervals (IPIs: 2, 4, 8, 16, 32 s). A single odorant was used throughout each session. ***D***, Representative responses from single units in OB and PCx. Left and right columns show average PSTHs for pulse 1 (P1) and pulse 2 (P2), respectively, at different IPIs. Spike times were aligned to the first sniff following each odor pulse; dashed lines indicate inhalation onset. Raster plots show trials grouped and color-coded by IPI. ***E***, Percent of OB and PCx cell-odor pairs with significant activation or suppression to P1. Mean ± SEM across sessions (OB: 22 sessions from 6 mice, 5–54 cells/session; PCx: 8 sessions from 3 mice, 34–129 cells/session). ***F***, Summary of significant second-pulse response changes across IPIs or during baseline breaths of equivalent distances. Mean ± SEM across sessions.

Individual neurons in OB and PCx showed reliable sniff-locked odor responses to P1 (**Fig. 1*D***). We first characterized P1 responses by comparing firing rates during the first respiration cycle following odor delivery with those during a pre-odor respiration cycle. In both regions, suppressive responses were more prevalent than excitatory responses (**Fig. 1*E***). This pattern was similar to that reported previously (Bolding et al. 2020), although the overall fraction of responsive cells was somewhat larger, possibly reflecting the higher odorant concentration used here. We then examined responses to the second odor pulse (P2) by comparing firing rates during the first respiration cycle following P2 with those following P1. Neural activity was differentially modulated depending on IPI. Consistent with widely observed adaptation at early stages of olfactory processing, many cells in both OB and PCx exhibited reduced firing to P2 (adapted responses, **Fig. 1*F***). A similar number of cells in both regions exhibited increased firing to P2 at short IPIs (facilitated responses, **Fig. 1*F***). In OB, the percentage of significantly adapted cells gradually decreased to near zero at increasing IPIs up to 32 s (**Fig. 1*F***). Facilitated responses in

OB were similarly prevalent at a 2 s IPI, but declined more rapidly and were rare by 16 s. Conversely, in PCx, facilitation was more prevalent than adaptation at longer delays with all short timescale effects recovering to near baseline by 32 s IPI (**Fig. 1*F***). These results do not support a purely global reduction of olfactory sensitivity on short timescales. Rather, recent odor history transiently modulates odor-evoked responses bidirectionally, revealing both facilitatory and adaptive dynamics in olfactory circuits, with distinct recovery profiles across OB and PCx.

### Recovery time from prior odor exposure in individual cells is broadly distributed

In individual adapted or facilitated cells, strong effects at short intervals often decayed smoothly as the inter-pulse interval increased. To characterize recovery in individual cells, we computed a modulation index that quantified the relative change from P1 to P2 and fit the index across IPIs with an exponential decay function (**Fig. 2*A,B*)**. We analyzed profiles for cell-odor pairs with significant repetition effects at the 2 s IPI and defined indices at all five IPIs (OB: n = 151; PCx: n = 147). Goodness of fit differed across groups (**Fig. 2*C***; Kruskal–Wallis, H(3) = 38.51, p = 2.21 × 10^−8^). R^2^ was higher for adapted than facilitated responses in both regions (Holm-adjusted Dunn comparisons: OB, p = 7.66 × 10^−5^; PCx, p = 0.0199), and for adapted responses in OB than PCx (p = 0.0372).

**Figure 2.**
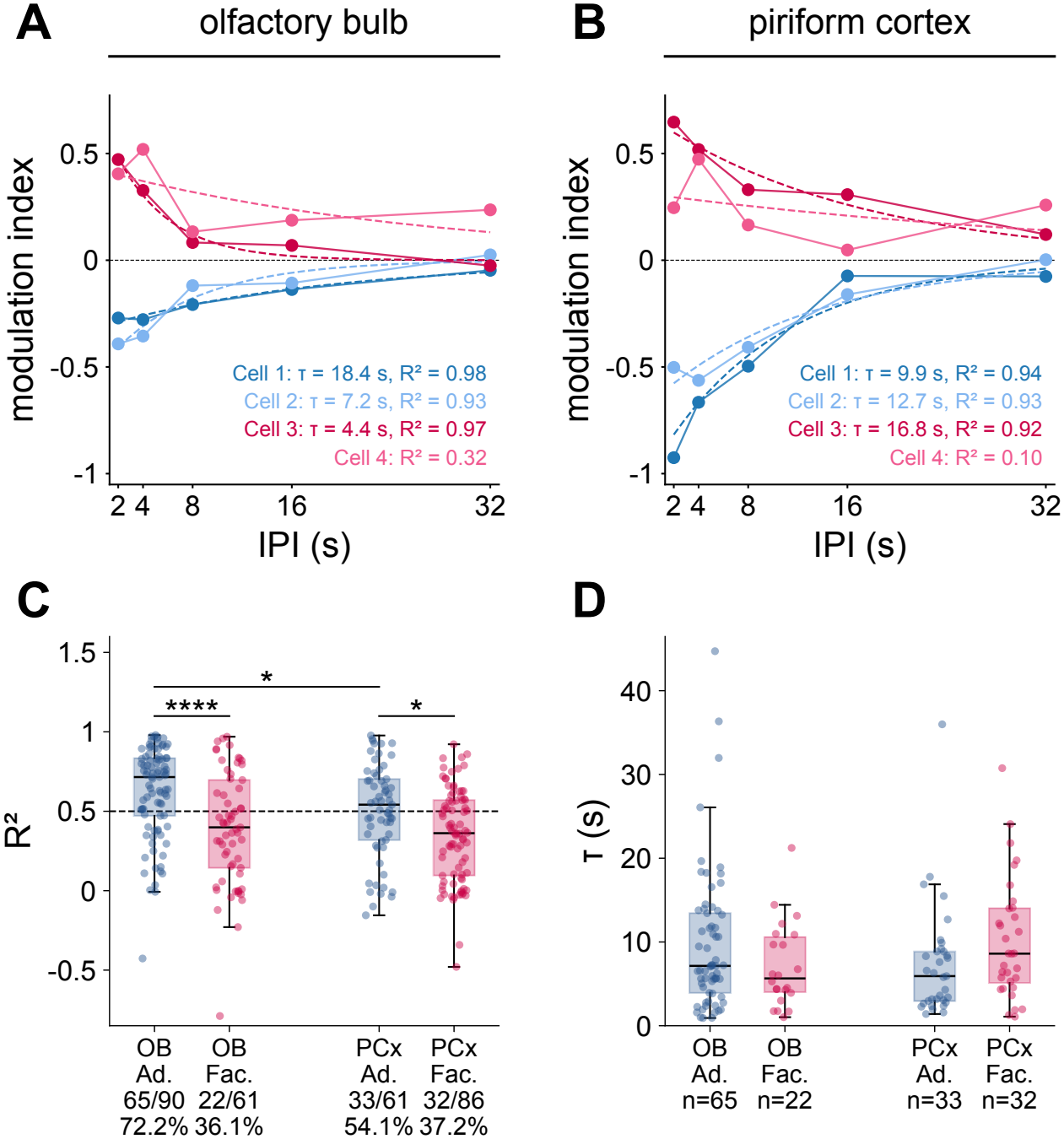
Short-timescale repetition effects have diverse temporal profiles in OB and PCx cell-odor pairs. Example modulation index trajectories for adapted and facilitated cell-odor pairs in OB (***A***) and PCx (***B***). The modulation index was computed as (P2 − P1)/(P2 + P1), where P1 and P2 are mean firing rates during the first sniff cycle following each pulse. Negative values indicate adaptation and positive values indicate facilitation. Dashed lines show exponential decay fits. Inset text lists R^2^ and, for adequately fitted examples, the fitted recovery time constant (τ). ***C***, Goodness of fit for adapted and facilitated cell-odor pairs with significant repetition effects at 2 s and defined modulation indices at all five IPIs. Category labels indicate the number and percentage meeting the R^2^ ≥ 0.5 criterion (dashed line). ***D***, Recovery time constants for pairs meeting this criterion. In (***C***) and (***D***), boxes show medians and interquartile ranges; whiskers extend to the most extreme observations within 1.5 interquartile ranges of the box. Dots show individual cell-odor pairs. Statistical comparisons used Kruskal–Wallis tests followed by Dunn’s pairwise comparisons, with Holm correction across six comparisons within each panel. Brackets indicate significant adjusted comparisons: p < 0.05 (*) or 0.0001 (****). Blue, adapted; magenta, facilitated.

We used R^2^ ≥ 0.5 as a criterion for adequate fit; a majority of adapted responses met this threshold, whereas facilitated responses were less often well described by exponential decay (OB: 72.2% adapted, 36.1% facilitated; PCx: 54.1% adapted, 37.2% facilitated). We characterized recovery time constants (τ) in pairs meeting the fit criterion (OB: 65 adapted, 22 facilitated; PCx: 33 adapted, 32 facilitated). The distributions of time constants for both adaptation and facilitation were broad and positively skewed, with many rapidly recovering pairs and a tail of more slowly recovering pairs (**Fig. 2*D***). Recovery time constants did not differ significantly among the four groups (**Fig. 2*D***; Kruskal–Wallis, H(3) = 4.78, p = 0.188). Overall, these results suggest that OB and PCx cells are sensitive to odor repetition across a broad distribution of time intervals rather than recovering on a single characteristic timescale. The population-level changes in P2 responses reflect both recovery over diverse timescales and nonmonotonic response profiles with stronger modulation at intermediate intervals.

### Dependence of short-timescale effects on initial response type and stimulus identity

We next examined how a unit’s response to P1 influenced its modulation during P2 at a 2 s IPI. In both OB and PCx, facilitated and adapted units showed distinct relationships with their initial responses (**Fig. 3**). In OB, most facilitated units had been suppressed during the first pulse (54.5%), whereas adapted units were more often initially activated (61.0%) (**Fig. 3*A***). A similar pattern was observed in PCx (**Fig. 3*B***), where facilitated units were predominantly previously suppressed (62.8%) and adapted units were primarily previously activated (52.4%). A smaller fraction of units in both regions was non-responsive during P1 yet still exhibited facilitation or adaptation during P2. Thus, the direction of P2 modulation depended strongly on the initial response of the unit, with facilitated units more likely to have initially suppressed responses and adapted units more likely to have initially activated responses.

**Figure 3.**
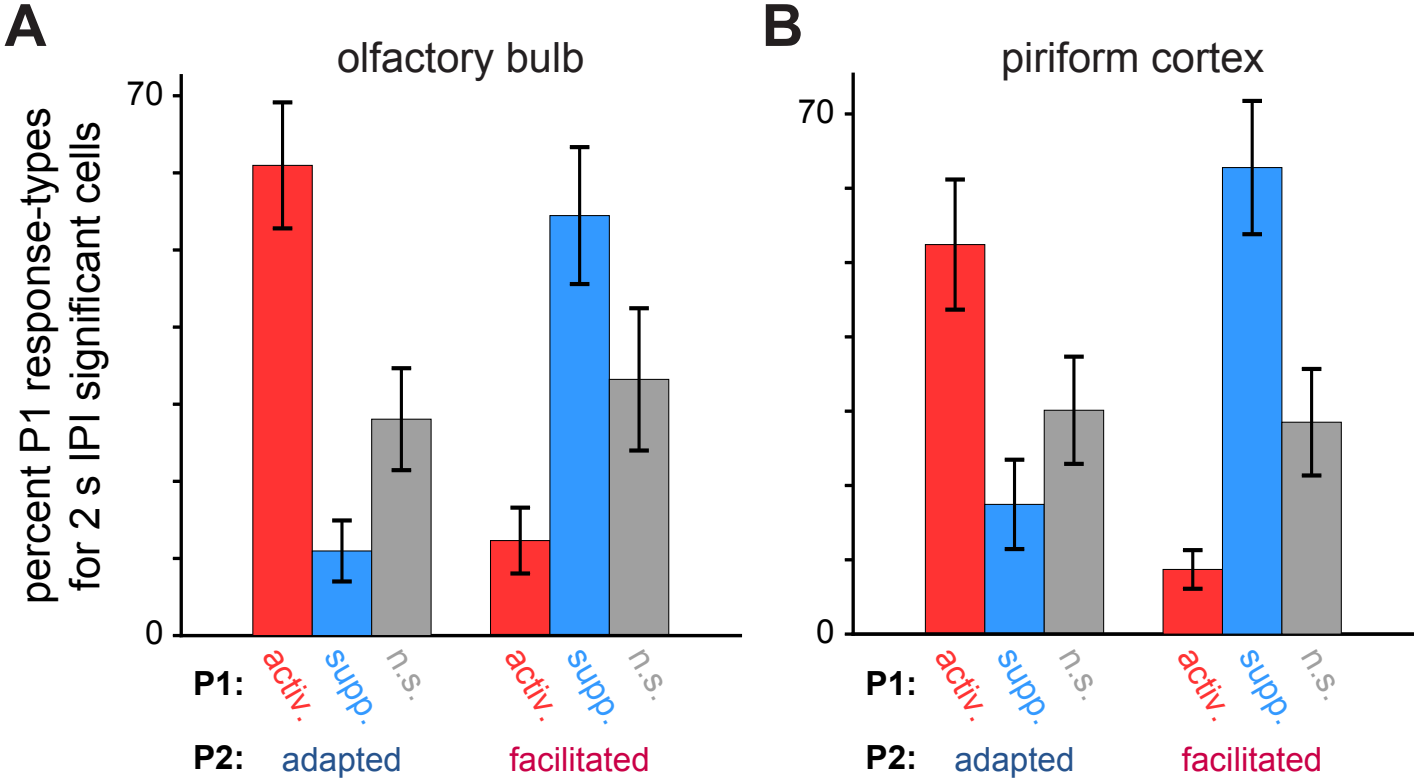
Cross-classification of first pulse and second pulse unit responses from 2s IPIs. First-pulse response types among OB (***A***) and PCx (***B***) cell-odor pairs significantly facilitated or adapted in response to the second odor pulse. P1 responses were classified as activated, suppressed, or nonresponsive by comparing first-sniff firing rates with baseline sniff activity. P2 responses were classified as facilitated or adapted relative to P1. Percentages are relative to the total number of cell-odor pairs in the corresponding P2 class within each session. The groups comprised 62 facilitated and 90 adapted pairs in OB, and 88 facilitated and 61 adapted pairs in PCx. Bars show mean ± SEM across contributing sessions: OB facilitated, n = 19 sessions; OB adapted, n = 17 sessions; PCx facilitated and adapted, n = 8 sessions each. Red, P1 activated; blue, P1 suppressed; gray, P1 nonresponsive.

Our stimulus panel consisted of three esters (MV, IA, and ET) and one carboxylic acid (isovaleric acid, ISV). To ask whether short-timescale effects are general across odors or stimulus-specific, we examined how P1 and P2 responses vary depending on stimulus identity. In both OB and PCx, rates of activated and suppressed P1 responses were similar across the three esters (**Fig. 4*A,C***). In OB, however, ISV elicited fewer suppressed responses (**Fig. 4*A***). Only one ISV recording was obtained in PCx, precluding robust statistical analysis. We note, however, that ISV produced numerically fewer activated responses than MV, IA, and ET while yielding a similar overall percentage of suppressed responses in PCx (**Fig. 4*C***).

**Figure 4.**
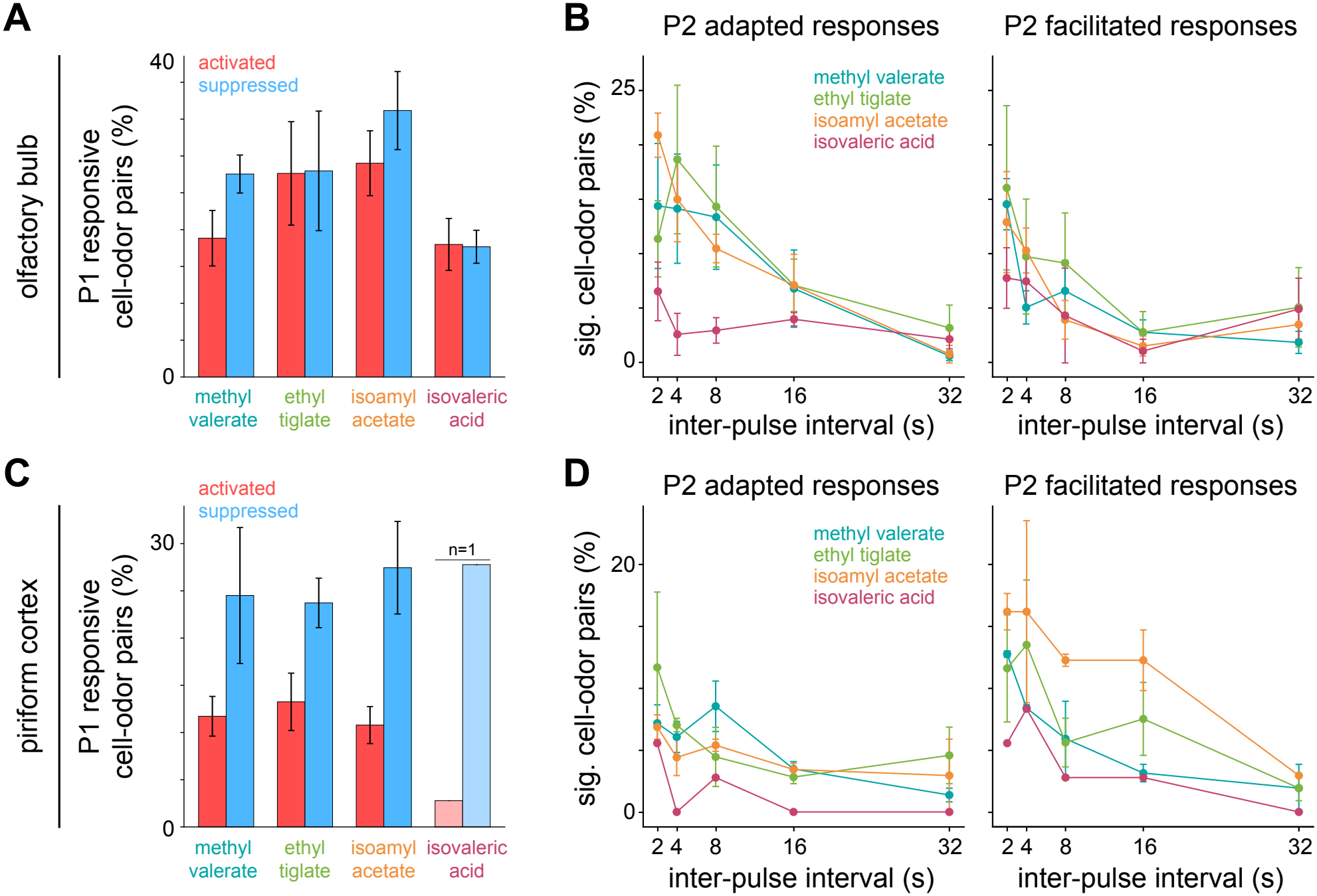
Odor identity shapes first and second pulse response dynamics in OB and PCx. First-pulse (P1) responses by odor in OB (***A***) and PCx (***C***). For each odor, the percentage of cell-odor pairs classified as Activated (red) or Suppressed (blue). Session counts per odor: OB: MV (n=7), ET (n=7), IA (n=4), ISV (n=4); PCx: MV (n=2), ET (n=3), IA (n=2), ISV (n=1). Bars show mean ± SEM across sessions. Second-pulse (P2) modulation by odor in OB (***B***) and PCx (***D***). Adapted responses are shown on the left and facilitated responses on the right as a function of inter-pulse interval. Mean ± SEM across sessions.

P2 facilitation in OB showed a similar prevalence and time course across all stimuli. P2 adaptation in OB was also similar across esters, but was markedly less prevalent for ISV (**Fig. 4*B***). In PCx, greater stimulus specific variability was evident in P2 facilitation, with IA producing the most facilitation and ISV producing the least (**Fig. 4*D***). The esters were approximately equally effective at producing P2 adaptation in PCx, whereas ISV was again substantially less likely to produce adaptation. Overall, these stimulus-dependent effects were broadly consistent with the tendency for facilitation to follow suppressed initial responses and adaptation to follow activated initial responses.

### Region-specific sub-sniff timing of adaptation and facilitation effects

The presence of facilitated responses in both OB and PCx argues against a simple model in which reduced receptor sensitivity is passively propagated through central circuits. Moreover, the prevalence of adaptation and facilitation across IPIs differs between OB and PCx (**Fig. 1*F***) suggesting that repetition effects are further shaped by circuit mechanisms downstream of OB output. If these effects primarily reflect a uniform inherited scaling of sensory input, adaptation and facilitation should follow similar temporal structure within the sniff. Conversely, temporal differences in their expression would point to mechanisms acting at specific phases of the odor response. We therefore examined the sub-sniff timing of repetition-sensitive responses.

Inspection of individual adapted and facilitated responses at the 2 s IPI suggests that adaptation is associated with earlier responses in both regions, whereas facilitation in PCx is expressed at longer latency from sniff onset (**Fig. 5*A-B***). To characterize the timing of these effects across the population, we compared P1 and P2 firing rates for each cell in successive 100 ms windows following the onset of the first inhalation. We then calculated the percentage of cells exhibiting significant adaptation or facilitation in each time window. In OB, facilitation was relatively sparse and distributed across the 1 s analysis window, consistent with substantial temporal heterogeneity (**Fig. 5*C***). By contrast, OB adaptation was concentrated in the 100 to 300 ms period after sniff onset (**Fig. 5*C***). PCx showed a markedly different temporal profile of repetition sensitivity. Adaptation was strongest early, within 100 ms of sniff onset, whereas facilitation was strongest around 300 ms after sniff onset, late in the sniff cycle (**Fig. 5*D***).

**Figure 5.**
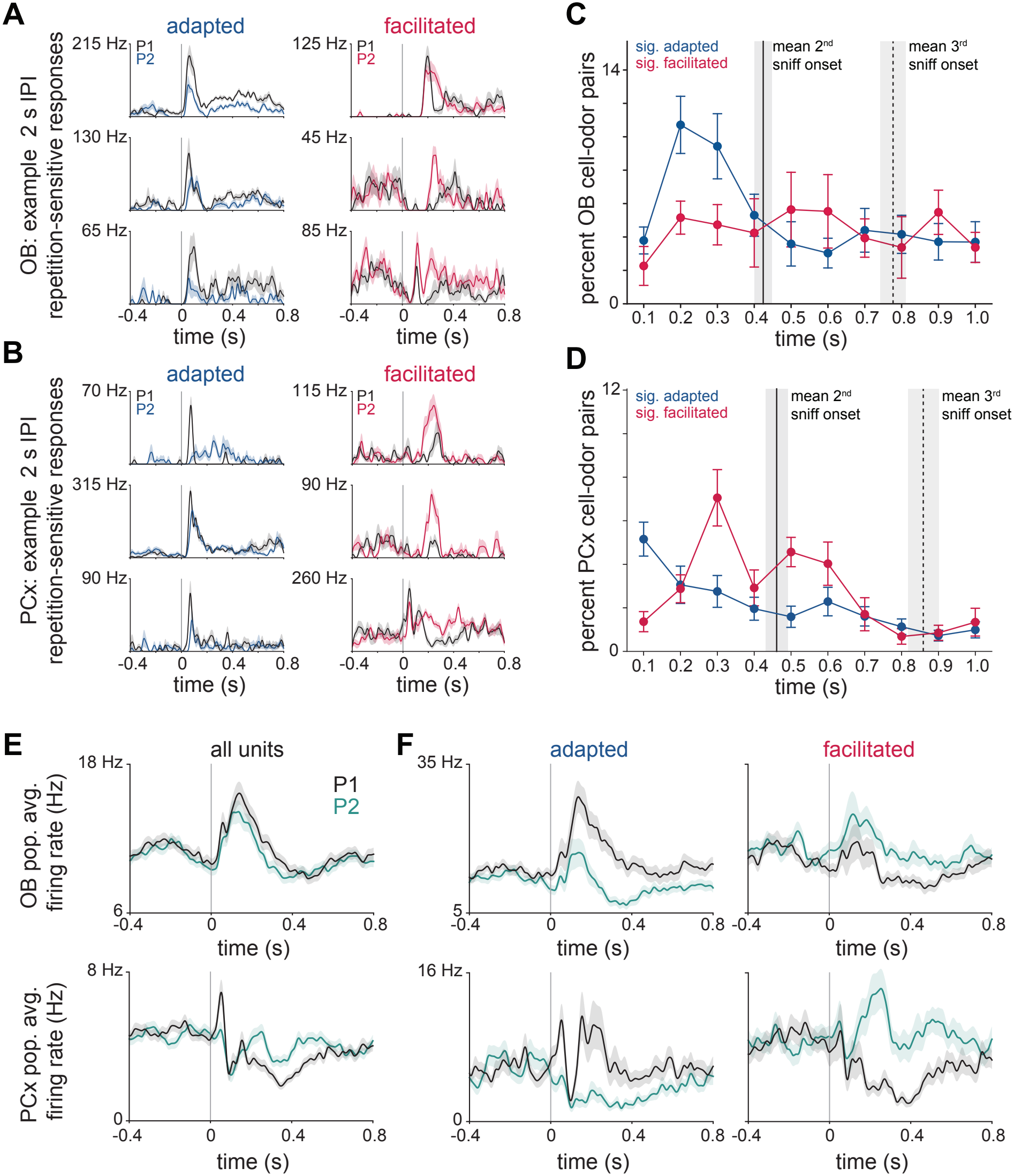
Time-resolved second-pulse modulation in OB and PCx. Example OB (***A***) and PCx (***B***) cell-odor pairs classified as adapted (blue) or facilitated (magenta). Black traces are P1 responses and colored traces are P2 responses at a 2 s inter-pulse interval, aligned to the onset of the first inhalation (*t* = 0). Percentage of OB (***C***) and PCx (***D***) cell-odor pairs that are significantly adapted (blue) or significantly facilitated (magenta) in successive 100 ms windows following the onset of the first inhalation (one-tailed rank-sum tests, α = 0.05). Mean ± SEM across sessions (OB: *n* = 22; PCx: *n* = 8). The solid vertical line and light gray band mark mean ± SEM timing of the second sniff onset after P2, and the dashed vertical line with darker gray band marks mean ± SEM timing of the third sniff onset. OB and PCx firing rate responses to P1 and P2 at the 2 s inter-pulse interval, averaged across all recorded cell-odor pairs (***E***; OB: *n* = 558, PCx: *n* = 703) or separately for adapted and facilitated cell-odor pairs (***F***; adapted: OB *n* = 90, PCx *n* = 61; facilitated: OB *n* = 62, PCx *n* = 88). Population analyses included data from all four odorants.

The prevalence of significantly adapted and facilitated responses does not establish how their firing-rate changes combine to affect net population activity. We therefore averaged P1 and P2 responses across all recorded cell-odor pairs to generate population PSTHs. In OB, repetition at the 2 s IPI produced a small reduction in mean firing through the first sniff cycle. In PCx, repetition reduced the initial response peak but increased firing later in the response (**Fig. 5*E***), consistent with the shifted prevalence of adapted and facilitated responses across time.

Separate averages for adapted and facilitated subsets further isolated the decreasing and increasing components of these population responses (**Fig. 5*F***). In OB, reductions in the adapted subset were generally larger than increases in the facilitated subset, with both effects distributed across time. In PCx, reduced firing in the adapted subset extended beyond the initial peak, indicating that later net population facilitation occurred despite continued adaptation in some cells. Fewer cells exhibited significant adaptation than facilitation in the 200–300 ms window (**Fig. 5*D***), consistent with the balance of these effects favoring increased population firing. Thus, repetition sensitivity was temporally structured within the sniff in both regions, but with a pronounced dissociation in PCx where adaptation was expressed early and facilitation emerged later in the odor response.

### Sniffing behavior is odor-specific and IPI-dependent during repeated stimulation

Altered neural responses in central olfactory regions during odor repetition may affect stimulus detection or identification. We therefore asked whether odor-evoked sniffing responses differed between the first and second pulse during 2 s IPI trials in the post-habituation phase of the session. To maintain an exact 2 s IPI, the second pulse was delivered at an uncontrolled sniff phase. We observed sniff rate adjustments as early as the later phases of the cycle spanning odor onset (sniff 0), most often as an extended sniff cycle (**Fig. 6*A***,***B***). Instantaneous sniff rates reliably decreased in response to MV and ET and increased in response to ISV on the first odor pulse (**Fig. 6*B***). This pattern was largely maintained in response to the second odor pulse. Instantaneous rate for the first sniff after odor delivery did not change between P1 and P2 for three of four odors, though sniff rates to ISV were significantly reduced (**Fig. 6*C***). Thus, the majority of odors continue to evoke odor-specific sniffing behavior during short-timescale repetition.

**Figure 6.**
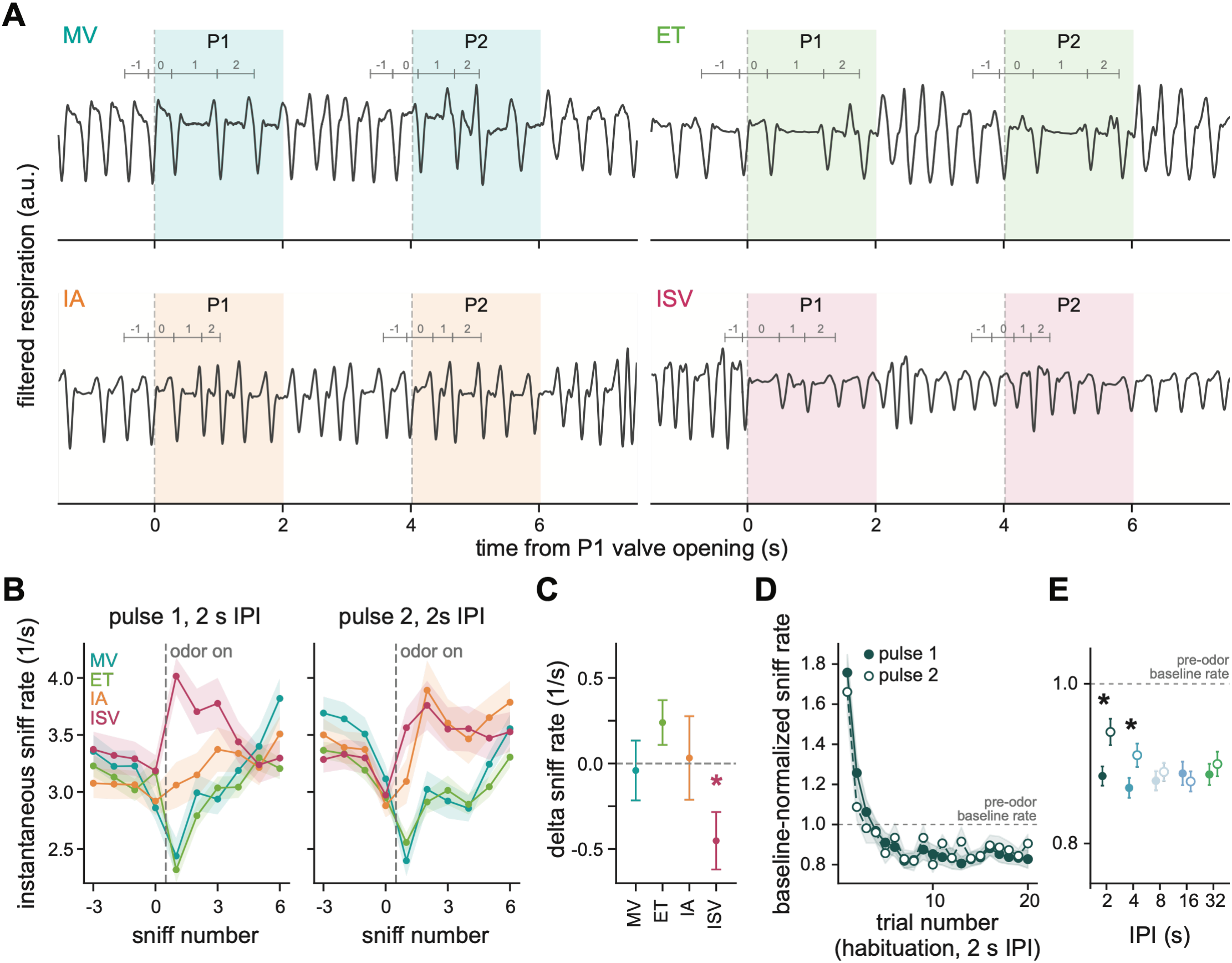
Odor-specific behavioral responses are preserved across short-timescale odor repetition. **A**, Example respiration traces during paired odor presentations at a 2 s IPI, shown separately by odor identity. Shading indicates odor delivery, and dashed vertical lines mark valve opening. Numbered horizontal bars identify sniff intervals. Sniff 0 spans valve opening, extending from the last inhalation onset before opening to the first inhalation onset afterward. ***B***, Odor-evoked instantaneous sniff rate across sniff number for pulse 1 and pulse 2 at 2 s IPI, shown separately by odor identity. Mean ± SEM across trials (combined across 38 recordings in 7 mice). Trial counts: MV n=90, ET n=120, IA n=80, and ISV n=90 per pulse. Dashed vertical line marks odor onset. ***C***, Change in sniff rate at the first post-odor sniff (pulse 2 - pulse 1) for each odor (mean ± SEM). Asterisk indicates significant difference from zero (p < 0.05, one-sample t-test on paired differences). ***D***, Baseline-normalized sniff rate across habituation trials at 2 s IPI for pulse 1 (filled) and pulse 2 (open). n=38 per habituation trial (1–20) for each pulse. ***E***, Baseline-normalized post-habituation sniff rate across IPIs (2–32 s) for pulse 1 and pulse 2 (n=380 per IPI per pulse). Dashed line indicating pre-odor baseline. Asterisks indicate significant pulse 1 vs pulse 2 differences within IPI (p < 0.05, paired t-test). Data were pooled across all four odors in (***D***) and (***E***).

We further examined sniff response changes during initial habituation trials (20 trials, 2 s IPI) pooled across all odors. Odor delivery elicited a robust increase in sniff rates on early trials (**Fig. 6*D***). Odor-evoked sniffing rate changes switched sign over repeated trials, exhibiting a small but reliable decrease late in the habituation curve. The overall effect of habituation over repeated trials was markedly stronger than the effect of 2 s IPI repetition within a trial (**Fig. 6*D***). Nevertheless, second pulse responses were subtly attenuated relative to first pulse responses, with smaller increases in early habituation and smaller decreases in late habituation. In post-habituation trials, we examined how attenuation of the sniff response depended on IPI and found significantly smaller deviations from baseline for P2 compared to P1 for 2 s and 4 s IPIs but not for longer IPIs (**Fig. 6*E***). Overall, odor-specific behavioral responses were largely preserved despite significant changes in neural population responses during short-timescale repetition.

### Population activity in OB and PCx conveys odor interval information

Neural responses during P2 in both OB and PCx exhibited reliable, graded variation across different IPIs. This raises the possibility that variation over repeated pulses carries reliable information about recent temporal history. To assess interval information in the population spiking response, we adopted a population decoding approach. We first constructed 50-cell pseudopopulations using firing rates measured during the first sniff following odor onset, compiled within each IPI and across all recordings and odors. Representative 50-cell pseudopopulation vectors showed distinct response patterns across IPIs in both OB and PCx (**Fig. 7*A***).

**Figure 7.**
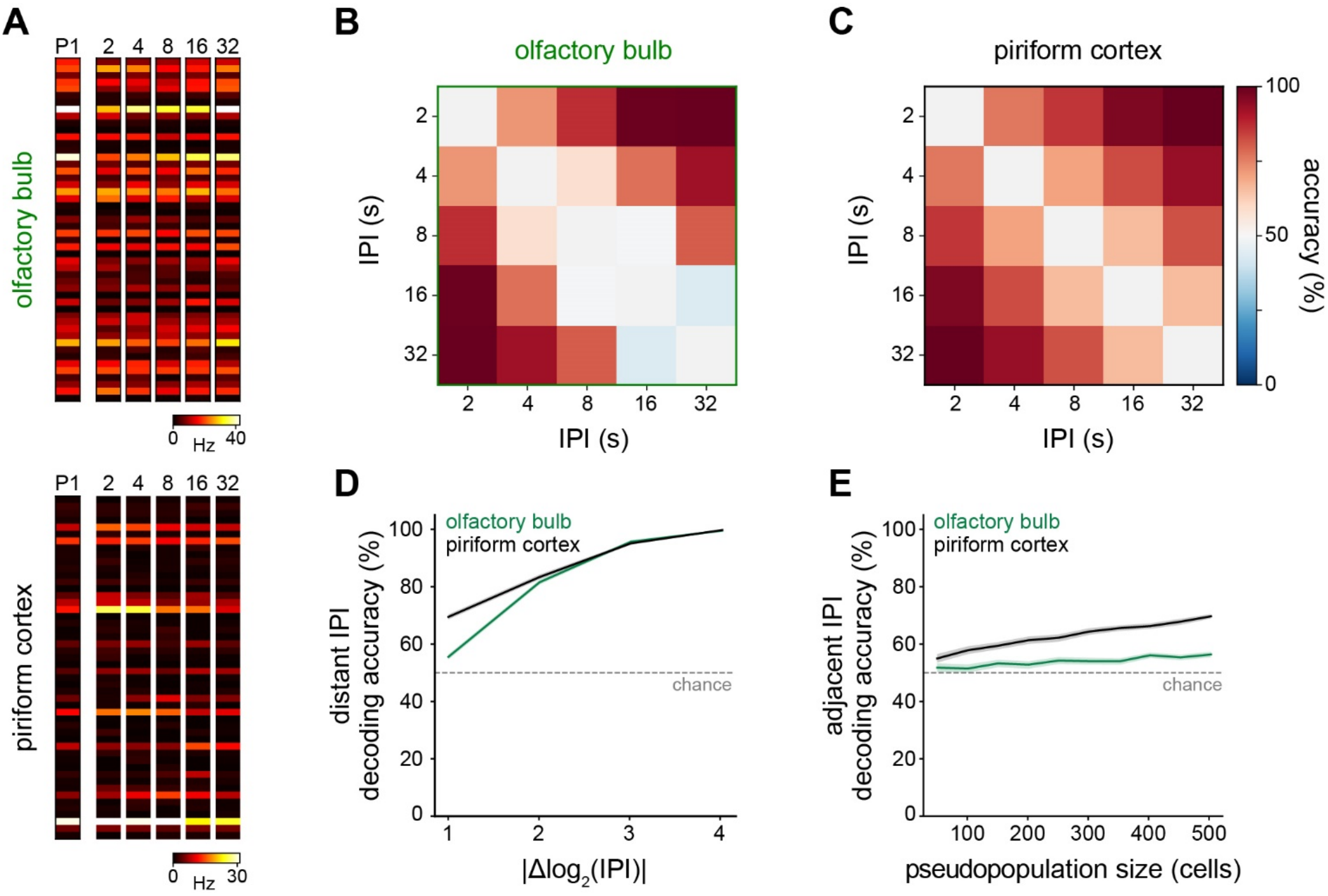
Pseudopopulation decoding of IPI in OB and PCx. **A**, Representative 50-cell pseudopopulation firing-rate vectors for OB (top) and PCx (bottom). Each strip shows the trial-averaged firing-rate vector across the same sampled cells for pooled P1 responses and P2 responses at each IPI (2, 4, 8, 16, 32 s). Pairwise IPI decoding accuracy for OB (***B***) and PCx (***C***), using linear SVM classifiers trained and tested with P2 responses. Each off-diagonal entry shows mean balanced accuracy for discriminating the corresponding IPI pair across pseudopopulation resampling permutations. Pseudopopulation size: 500 cells. ***D***, Pairwise IPI decoding accuracy collapsed by temporal separation and plotted against |Δlog2(IPI)| for 500-cell pseudopopulations. Accuracy increased with larger IPI separation in both OB and PCx, with higher accuracy in PCx than OB across temporal separations. Dashed line indicates chance. ***E***, Adjacent-IPI decoding accuracy for 2 vs 4 s, 4 vs 8 s, 8 vs 16 s, and 16 vs 32 s as a function of pseudopopulation size. Lines show mean balanced accuracy across adjacent IPI pairs, and shaded bands indicate bootstrap 95% confidence intervals of the mean across pseudopopulation resamples.

We tested the accuracy of a linear support vector machine classifier in pairwise binary IPI decoding tasks, distinguishing IPI pairs using P2 pseudopopulation responses. P2 responses in both regions carried robust information about trial IPI (**Fig. 7*B***,***C***). Collapsing pairwise decoding performance across IPI pairs demonstrated that classification accuracy scaled monotonically with the absolute temporal separation between intervals (**Fig. 7*D***). Classifiers trained on responses from both OB and PCx approached 100% decoding accuracy when distinguishing the most distant IPI pair (2 s vs 32 s, **Fig. 7*B-D***). Decoding accuracy for adjacent IPI pairs (i.e., 2 s vs 4 s or 16 s vs 32 s) was higher for PCx populations than for OB populations, where performance was only modestly above chance (**Fig. 7*D***).

We further quantified decoding accuracy for adjacent IPI pairs across increasing pseudopopulation sizes. Adjacent-pair decoding improved gradually as additional neurons were included, consistent with distributed population coding of temporal structure (**Fig. 7*E***). However, decoding in OB remained only modestly above chance even for large pseudopopulations, whereas PCx exhibited consistently higher performance across all sampled population sizes. Together, these findings suggest that temporal information about preceding odor encounters is represented in both OB and PCx populations, with greater adjacent interval discriminability in PCx than OB.

## Discussion

Repeated odor stimulation at short time intervals produces an attenuated neural response across a range of experimental conditions, though the magnitude and recovery time of this effect depend on the preparation and stimulation protocol (Kurahashi and Menini 1997; Reisert and Matthews 2001; Verhagen et al. 2007). In awake in vivo imaging using a stimulus panel overlapping with our own study, both ORN terminals and M/T cells exhibited measurable but incomplete adaptation during repeated stimulation separated by seconds (Storace and Cohen 2021). Subsequent imaging in awake mice showed that adaptation varied across M/T glomeruli, increased with odor concentration, and persisted in some glomeruli at intervals as long as 30 s (Subramanian et al. 2025). Our electrophysiological recordings were designed to determine how downstream circuits respond to odor repetition at these timescales. We found adaptation in some neurons, but many others increased their firing despite the expected reduction in sensory input. The relative prevalence of these adaptation and facilitation effects varies across brain regions and depends on time interval, with responses recovering to first-pulse response levels over the course of ∼32 s. Thus, our recordings are inconsistent with a uniformly attenuated response in OB and PCx during odor repetition at short intervals.

Previous studies have reported heterogeneous effects of repeated odor sampling on OB odor responses, including both glutamatergic input to M/T cells and M/T activity itself (Díaz-Quesada et al. 2018; Eiting and Wachowiak 2020; Moran et al. 2021). During sustained odor presentation, repeated inhalation can produce increases or decreases in these responses. Our results extend these observations to separate odor encounters, showing that both adaptation and facilitation persist across odor-free intervals lasting tens of seconds. In PCx, previous single-unit recordings in anesthetized rats described a strong, odor-specific suppression of responses following prolonged (50 s) odor exposure, despite relatively maintained M/T cell responses (Wilson 1998, 2000). This strong, predominantly suppressive effect supports the interpretation that PCx filters constant background odors to maintain sensitivity to dynamic stimuli (Kadohisa and Wilson 2006). Our data differ markedly from these prior results, though methodological differences may contribute to the divergence. Our short interval protocol was preceded by habituation trials to isolate short timescale effects, our odor pulses lasted only 2 s compared with the 50 s exposures used in those protocols, and the animals were awake. Nevertheless, our data demonstrate under these conditions that PCx neurons in awake mice can maintain or increase their firing responses to repeated odor encounters separated by seconds to tens of seconds. These findings suggest that the propensity for adapted and facilitated responses differs only quantitatively between OB and PCx rather than constituting a major distinguishing feature of their functional roles on this timescale.

Adapted cells in both OB and PCx were most often activated by odor on the first pulse. This bias may partly arise because reductions from an elevated first-pulse response are easier to detect statistically, whereas initially suppressed cells have a limited range for further reductions in firing rate. Broad olfactory adaptation is expected from previous results and could be largely inherited from the olfactory periphery, though the evidence discussed above indicates that each stage of olfactory processing possesses additional mechanisms for reducing responsiveness to sustained or repeated stimulation. Facilitated responses in either region were most often initially suppressed by odor. This is consistent with the facilitated cells being initially targeted by odor-evoked inhibitory mechanisms that are alleviated on the second pulse. One possibility is that adapted and facilitated responses are linked by a disinhibitory chain, wherein adaptation reduces excitatory drive to inhibitory cells targeting facilitated cells. Additional synaptic mechanisms, such as activity-dependent reductions in inhibition demonstrated in OB, could also contribute to facilitation during repeated odor encounters (Dietz and Murthy 2005). Though short timescale effects may be explained by rebalanced excitation and inhibition in both regions, the relative timing of adaptation and facilitation differs between OB and PCx. In OB, repetition primarily changes response amplitude while largely preserving the overall temporal profile. By contrast, in PCx, adaptation preferentially affects the early (<100 ms) peak, while facilitation is more prevalent later in the response. This temporal separation is consistent with the organization of excitation and feedback inhibition in PCx, where initial excitation recruits a rapidly rising and sustained feedback inhibitory response (Bolding and Franks 2018). A reduction in early excitation on the second pulse could therefore reduce recruitment of feedback inhibition, allowing greater firing later in the response.

Our data support an account in which adaptation quantitatively reduces the impact of repeated stimuli for some neurons, partially consistent with a background filtering operation (Kadohisa and Wilson 2006). However, incomplete adaptation, response facilitation, and preserved odor-evoked sniffing responses to the second pulse at the 2 s interval (**Fig. 6**) indicate that animals remain responsive to repeated odor input even at short intervals. Recovery from adaptation and facilitation occurred over a wide range of timescales within OB and PCx populations. An interval sufficient for one neuron to recover may leave another substantially adapted or facilitated. The population therefore has no single common recovery interval, and this diversity provides a basis for distinguishing the time since the preceding odor encounter across a broad temporal range. Indeed, population responses to the second pulse carried information about the interval since the preceding encounter, as demonstrated by interval decoding in both OB and PCx (**Fig. 7**). Given appropriate downstream integration, these responses could contribute to estimates of odor intermittency or frequency and thereby inform odor source localization (Jayaram et al. 2022; Gumaste et al. 2024). These short timescale changes in central olfactory coding properties thus provide one potential neural basis for the demonstrated ability of rodents to make serial comparisons during navigation along odor trails or within odor plumes (Khan et al. 2012; Findley et al. 2021).

The persistence of central responses to repeated odors raises the question of how these neural effects relate to perceptual habituation, the decline in perceived odor intensity during repeated or prolonged exposure (Pellegrino et al. 2017). Human psychophysical studies demonstrate reductions in perceived odor intensity and elevations in detection thresholds following odor exposure (Dalton and Wysocki 1996; Sirotin et al. 2015). Our findings indicate that substantial odor-driven activity remains available in OB and PCx, including responses that increase with repetition. Perceptual habituation could therefore depend on how downstream circuits weight the adapted and facilitated components of these responses. Stimulus concentration may also influence this relationship. Adaptation of M/T glomerular responses in awake mice increases with odor concentration (Subramanian et al. 2025), whereas stronger odors take longer to disappear from human perception during continuous exposure (Stuck et al. 2014). Our mice exhibited sniff responses consistent with preserved odor detection. Thus, the stimuli used here may remain detectable despite neural adaptation, possibly at a reduced perceptual intensity. Future experiments combining neural recordings with behavioral measures of detection and perceived intensity across concentrations would help resolve the apparent discrepancy between the maintained or facilitated neural responses observed here and the decline in perceived odor intensity reported in psychophysical studies.

## Methods

### Mice

Male and female C57BL/6J mice (n = 7 total; Jackson Laboratory, #000664) were housed under standard conditions (12 hr light/dark cycle, ad libitum chow and water). Neural recordings from one mouse were excluded because histological examination showed that the recording site was outside PCx, leaving six mice contributing to neural analyses. Sniffing analyses included all seven mice. All experimental protocols were approved by the Monell Institutional Animal Care and Use Committee (IACUC).

### Surgical procedures

Mice were anesthetized with isoflurane (5% induction, 1.5-2% maintenance) during headpost implantation and given analgesics subcutaneously (Meloxicam 5 mg/kg). An incision was made on the midline and the periosteum was removed from the entire skull surface. Recording sites were marked on the skull; central OB was targeted using the rhinal vein as a landmark while PCx was marked using coordinates relative to bregma (+1.32 mm anterior, 2.85 mm lateral). A custom titanium headpost was then lowered into place with a stereotaxic arm and fixed to the skull with Metabond (Parkell, Inc.). Animals were then given 3 days of postoperative injections of the same analgesic used during surgery and given a week to recover from headpost implantation. Approximately 24 hours before the first recording in each animal, a craniotomy was performed under isoflurane anesthesia to expose the previously marked recording site. The craniotomy site was covered with Kwik-Cast (WPI) in between recording sessions.

### Head-fixation and electrode placement

Mice were habituated to head-fixation for 3 days using progressively longer 20, 40, and 60-minute sessions prior to experiments. Probes spanning 223 µm along the dorsal-ventral axis with 64 channels across 2 shanks were used for all recordings (NeuroNexus, A2×32-Poly5-10mm-20s-200-100). On the day of recording, probes were positioned over the PCx or the olfactory bulb craniotomy using a Sutter MP-285 Micromanipulator (Sutter Instrument, Novato, CA). For PCx recordings, probes were lowered to approximately 3.5–4 mm ventral from the brain surface. Local field potential (LFP) phase reversal and high-density spiking activity found at this depth indicated adequate targeting around layer II of PCx. For OB recordings, probes were lowered approximately 2 – 2.5 mm ventral from the OB surface until high density spiking activity characteristic of the ventral OB was localized. Prior to recording, the back of the probe was painted with a fluorescent dye (DiI or DiO, Life Technologies) and probe position was confirmed post-hoc in histological sections.

### Extracellular recordings data acquisition

Electrophysiological signals were acquired using an adaptor (NeuroNexus, A64-OM32×2) connected to a headstage (NeuroNexus, Smartlink64) to digitize raw signal at 30 kHz before sending them to a central acquisition system (NeuroNexus, Smartbox Pro). Experimental events and respiration signal were also acquired through digital and analog inputs to the same system. Respiration was monitored with a microbridge mass airflow sensor (Honeywell, AWM3300V) positioned directly opposite the animal’s nose. Negative airflow corresponds to inhalation and negative changes in the voltage of the sensor output. Data were visualized for online analysis and recorded using Radiens Allego software (NeuroNexus).

### Odor stimuli and delivery

The odorants used were methyl valerate (Sigma Aldrich, 148997), isovaleric acid (Sigma Aldrich, 129542), isoamyl acetate (Sigma Aldrich, 112674), and ethyl tiglate (Sigma Aldrich, W246000). All odorants were diluted to 2% (v/v) in caprylic/capric triglyceride (CCT, Spectrum Chemicals, C3456).

Odors were delivered using an olfactometer based on prior designs (Bolding and Franks 2017), controlled by custom software written using Bonsai Rx (Lopes et al. 2015). The olfactometer contained separate odorized and neutral air paths maintained at 1 L/min using mass flow controllers (Alicat). A final valve (NResearch) controlled which path was delivered to the animal and which was directed to exhaust.

Each session used a single odor, and each trial consisted of two 2 s pulses of that odor. Before pulse 1 (P1), air was directed through the odor vial and the odorized stream was routed to exhaust for a 2 s equilibration period. The final valve was then switched during exhalation to direct odorized air to the nose and neutral air to exhaust. Pulse 2 (P2) was delivered after an inter-pulse interval (IPI) of 2, 4, 8, 16, or 32 s, measured from P1 offset to P2 onset, using the same equilibration period. Between trials, neutral air was directed to the nose and air was passed through a neutral vial to clear shared olfactometer lines.

Twenty habituation trials with a 2 s IPI were delivered at the start of each session to suppress odor novelty effects. Each variable IPI was subsequently repeated ten times in pseudorandomized order, with approximately 40 s between P2 offset and P1 onset on the following trial.

### Spike sorting and unit curation

Raw binary recordings were high-pass filtered at 500 Hz and locally average-referenced using SpikeInterface, with reference channels located 100–300 µm from each channel. Spike sorting was performed using Kilosort 4.0.20 with internal common-median referencing and 300 Hz high-pass filtering enabled (universal template threshold = 9, learned template threshold = 10, drift correction disabled).

Units were required to have “good” labels in both stored quality classifications (quality and SI_quality) and to meet the following criteria:

- Inter-spike-interval (ISI) violation ratio < 0.5 (SpikeInterface metric)
- Presence ratio > 0.9 (SpikeInterface metric)
- SpikeInterface amplitude cutoff < 0.1
- Kilosort template amplitude > 10
- Overall firing rate > 0.2 Hz

Firing-rate stability was assessed after habituation using nominal 600 s bins spanning each unit’s first to last retained spike, with firing rates calculated using each bin’s actual duration. Units were required to have at least two bins, no zero-rate bins, and a maximum/minimum firing-rate ratio ≤10.

Recordings with fewer than five units meeting the above quality criteria were excluded from all electrophysiological analyses.

### Respiration alignment and sniffing analysis

Respiration traces were downsampled to 1 kHz, smoothed using a fifth-order Savitzky–Golay filter with a 185 ms window, and locally detrended using 2 s windows with 0.5 s overlap. A moving root-mean-square (RMS) amplitude estimate was calculated using a 1 s window to establish adaptive thresholds for inhalation detection. Inhalation onset was defined as the negative-going crossing of −0.2 times the local RMS preceding each detected inhalation peak. A sniff cycle was defined as the interval between consecutive inhalation onsets. Neural responses were aligned to the first inhalation onset following odor delivery for each pulse and quantified either over the first sniff cycle or within fixed-duration time windows following inhalation onset.

For behavioral analyses, instantaneous sniff rate was calculated as the reciprocal of sniff cycle duration. Differences in instantaneous sniff rate between P2 and P1 during the first complete sniff cycle following odor delivery were assessed separately for each odorant at the 2 s IPI using one-sample t-tests on paired trial differences. Baseline-normalized sniff rate was calculated by dividing the sniff rate during each 2 s odor pulse by the baseline sniff rate, measured over a 5 s window beginning 6 s before P1 onset. The same baseline was used for both pulses within each trial. Baseline-normalized P1 and P2 sniff rates were compared separately at each IPI using paired t-tests.

### Cell responsivity measures

Activation and suppression to a given pulse were determined using one-sided Wilcoxon rank-sum tests in the relevant direction (threshold of p < 0.05). For P1 response analysis, firing rate of a given cell in the first sniff cycle after odor delivery was compared to a control breath 3 sniffs prior to the odor. For facilitation and adaptation to P2, firing rate was similarly calculated in the first sniff cycle and compared to the P1 first sniff response. Percentages of activated, suppressed, facilitated, and adapted cells were calculated separately for each recording session. For P1/P2 cross-classification at the 2 s IPI, cell-odor pairs were first classified as significantly adapted or facilitated on P2. Within each P2 class, we calculated the percentages initially activated, suppressed, or nonresponsive to P1 for each session containing at least one cell in that class. Percentages were then averaged across contributing sessions and reported as mean ± SEM.

### Modulation index and recovery analysis

To quantify repetition effects in individual cell-odor pairs, we calculated a modulation index, MI = (P2 − P1)/(P2 + P1), where P1 and P2 are mean firing rates during the first sniff cycle following each pulse, calculated separately at each IPI. The index ranges from −1 to 1, with negative values indicating adaptation and positive values indicating facilitation. Indices were undefined when both firing rates were zero. Recovery across IPIs was described using the exponential function MI(t) = A × e^(−t/τ),^ where t is the IPI, A is the amplitude, and τ is the recovery time constant. A and τ were jointly estimated by bounded nonlinear least squares, with A constrained between −1 and 1 and τ between 0.1 and 300 s. Fits required at least three IPIs with defined modulation indices. Population analyses included cell-odor pairs with significant repetition effects at the 2 s IPI and defined indices at all five IPIs. Goodness of fit was quantified using R^2^, and we used R^2^ ≥ 0.5 as a criterion for including fitted time constants in the recovery-time distributions. R^2^ and τ were compared separately across the four groups defined by region and response polarity using Kruskal–Wallis tests followed by two-sided Dunn pairwise comparisons. Holm correction was applied across the six comparisons within each analysis.

### Time-resolved measurements

PSTH plots were estimated using a kernel density function with a Gaussian kernel of 10 ms and a timestep of 1 ms applied to individual P1 or P2 trials for a given cell. Each pulse was aligned as before, with t = 0 corresponding to the start of inhalation for each PSTH. For average PSTH plots across cells, trials were first averaged for each given cell, then mean and SEM were calculated across cells. To characterize adaptation and facilitation over time, we applied the same classification procedure described above using successive 100 ms windows starting at t = 0. For each window, we calculated the percentages of significantly adapted and facilitated units within each recording session and computed the mean and SEM across sessions within each region.

### Inter-pulse interval decoding

Linear support vector machines (SVMs) were used to discriminate pairs of IPIs from P2 firing rates during the first sniff cycle after odor delivery. Sessions were included if they contained at least one QC-passing unit and at least ten valid post-habituation P2 responses at each of the five IPIs. All QC-passing units from eligible sessions were pooled across recording sessions and odors within each region. For the main analysis, pseudopopulations of 500 units were sampled without replacement over 100 repetitions, with each sampled population used for all ten binary IPI comparisons. Within each binary comparison, ten responses per IPI were used for every sampled unit. Each pseudotrial concatenated the corresponding ordinal response from every sampled unit, preserving trial alignment within sessions.

Class-balanced linear SVMs were evaluated using shuffled, stratified five-fold cross-validation. Within each outer training fold, three-fold stratified cross-validation selected the regularization parameter C from 0.001, 0.003, 0.01, and 0.03 using balanced accuracy. Firing-rate features were standardized within training folds. The selected model was fitted to the outer training data and evaluated on the held-out fold. Balanced accuracy was averaged across outer folds and then across the 100 repetitions, with new cross-validation splits for each comparison and repetition.

Accuracy was summarized for individual IPI pairs or grouped by the number of doubling steps separating the IPIs. To examine population-size dependence, pseudopopulation size was varied from 50 to 500 units in increments of 50, and accuracy was averaged across the four adjacent-IPI comparisons within each repetition. Confidence bands show 95% bootstrap confidence intervals of the mean, calculated using 1,000 resamples of the repetition-level scores.

## Data and code availability

All data and code will be made publicly available upon publication.

## Author contributions

M.G.F., I.F.C., and K.A.B. conceived the study, analyzed data, and wrote the manuscript. M.G.F. and I.F.C. performed experiments. M.D. and K.A.B. supervised the project and acquired funding. All authors reviewed and approved the final manuscript.

## Acknowledgements

We thank Johannes Reisert and Minghong Ma for helpful discussions and for sharing their knowledge and insight throughout the project and during manuscript preparation, and Sandra Lin, Moona Kim, and Wisdom Iwueze for technical support.

## References

Boero, Luis E., Hao Wu, Joseph D. Zak, et al. 2026. “Perception and Neural Representation of Intermittent Odor Stimuli in Mice.” Nature Communications 17 (1): 5575. 10.1038/s41467-026-72445-1.

Bolding, Kevin A., and Kevin M. Franks. 2017. “Complementary Codes for Odor Identity and Intensity in Olfactory Cortex.” eLife 6 (April): e22630. 10.7554/eLife.22630.

Bolding, Kevin A., and Kevin M. Franks. 2018. “Recurrent Cortical Circuits Implement Concentration-Invariant Odor Coding.” Science 361 (6407): eaat6904. 10.1126/science.aat6904.

Bolding, Kevin A., Shivathmihai Nagappan, Bao-Xia Han, Fan Wang, and Kevin M. Franks. 2020. “Recurrent Circuitry Is Required to Stabilize Piriform Cortex Odor Representations across Brain States.” eLife 9 (July): e53125. 10.7554/eLife.53125.

Carey, R. M., and M. Wachowiak. 2011. “Effect of Sniffing on the Temporal Structure of Mitral/Tufted Cell Output from the Olfactory Bulb.” Journal of Neuroscience 31 (29): 10615–26. 10.1523/JNEUROSCI.1805-11.2011.

Celani, Antonio, Emmanuel Villermaux, and Massimo Vergassola. 2014. “Odor Landscapes in Turbulent Environments.” Physical Review X 4 (4): 041015. 10.1103/PhysRevX.4.041015.

Dalton, P. 2000. “Psychophysical and Behavioral Characteristics of Olfactory Adaptation.” Chemical Senses 25 (4): 487–92. 10.1093/chemse/25.4.487.

Dalton, P., and Charles J. Wysocki. 1996. “The Nature and Duration of Adaptation Following Long-Term Odor Exposure.” Perception & Psychophysics 58 (5): 781–92. 10.3758/BF03213109.

Díaz-Quesada, Marta, Isaac A. Youngstrom, Yusuke Tsuno, Kyle R. Hansen, Michael N. Economo, and Matt Wachowiak. 2018. “Inhalation Frequency Controls Reformatting of Mitral/Tufted Cell Odor Representations in the Olfactory Bulb.” The Journal of Neuroscience 38 (9): 2189–206. 10.1523/JNEUROSCI.0714-17.2018.

Dietz, Shelby B., and Venkatesh N. Murthy. 2005. “Contrasting Short-term Plasticity at Two Sides of the Mitral–Granule Reciprocal Synapse in the Mammalian Olfactory Bulb.” The Journal of Physiology 569 (2): 475–88. 10.1113/jphysiol.2005.095844.

Eiting, Thomas P., and Matt Wachowiak. 2020. “Differential Impacts of Repeated Sampling on Odor Representations by Genetically-Defined Mitral and Tufted Cell Subpopulations in the Mouse Olfactory Bulb.” The Journal of Neuroscience 40 (32): 6177–88. 10.1523/JNEUROSCI.0258-20.2020.

Findley, Teresa M., David G. Wyrick, Jennifer L. Cramer, et al. 2021. “Sniff-Synchronized, Gradient-Guided Olfactory Search by Freely Moving Mice.” eLife 10 (May): e58523. 10.7554/eLife.58523.

Ghatpande, Ambarish S., and Johannes Reisert. 2011. “Olfactory Receptor Neuron Responses Coding for Rapid Odour Sampling.” The Journal of Physiology 589 (9): 2261–73. 10.1113/jphysiol.2010.203687.

Gumaste, Ankita, Keeley L. Baker, Michelle Izydorczak, et al. 2024. “Behavioral Discrimination and Olfactory Bulb Encoding of Odor Plume Intermittency.” eLife 13 (March): e85303. 10.7554/eLife.85303.

Jayakumar, Siddharth, Nicola Rigolli, Mohammed Mostafizur Rahman, et al. 2025. “Mice Navigate Scent Trails Using Predictive Policies.” Preprint, Neuroscience, September 1. 10.1101/2025.08.27.672631.

Jayaram, Viraaj, Nirag Kadakia, and Thierry Emonet. 2022. “Sensing Complementary Temporal Features of Odor Signals Enhances Navigation of Diverse Turbulent Plumes.” eLife 11 (January): e72415. 10.7554/eLife.72415.

Kadohisa, Mikiko, and Donald A. Wilson. 2006. “Olfactory Cortical Adaptation Facilitates Detection of Odors Against Background.” Journal of Neurophysiology 95 (3): 1888–96. 10.1152/jn.00812.2005.

Khan, Adil Ghani, Manaswini Sarangi, and Upinder Singh Bhalla. 2012. “Rats Track Odour Trails Accurately Using a Multi-Layered Strategy with near-Optimal Sampling.” Nature Communications 3 (1): 703. 10.1038/ncomms1712.

Kurahashi, Takashi, and Anna Menini. 1997. “Mechanism of Odorant Adaptation in the Olfactory Receptor Cell.” Nature 385 (6618): 725–29. 10.1038/385725a0.

Lopes, Gonçalo, Niccolò Bonacchi, João Frazão, et al. 2015. “Bonsai: An Event-Based Framework for Processing and Controlling Data Streams.” Frontiers in Neuroinformatics 9 (April). 10.3389/fninf.2015.00007.

Moran, Andrew K., Thomas P. Eiting, and Matt Wachowiak. 2021. “Dynamics of Glutamatergic Drive Underlie Diverse Responses of Olfactory Bulb Outputs in Vivo.” Eneuro 8 (2): ENEURO.0110-21.2021. 10.1523/ENEURO.0110-21.2021.

Murphy, Gabe J., Lindsey L. Glickfeld, Zev Balsen, and Jeffry S. Isaacson. 2004. “Sensory Neuron Signaling to the Brain: Properties of Transmitter Release from Olfactory Nerve Terminals.” The Journal of Neuroscience 24 (12): 3023–30. 10.1523/JNEUROSCI.5745-03.2004.

Pellegrino, R., C. Sinding, R. A. De Wijk, and T. Hummel. 2017. “Habituation and Adaptation to Odors in Humans.” Physiology & Behavior 177 (August): 13–19. 10.1016/j.physbeh.2017.04.006.

Rando, Marco, Martin James, Alessandro Verri, Lorenzo Rosasco, and Agnese Seminara. 2025. “Q-Learning with Temporal Memory to Navigate Turbulence.” eLife 13 (July): RP102906. 10.7554/eLife.102906.3.

Reddy, Gautam, Venkatesh N. Murthy, and Massimo Vergassola. 2022. “Olfactory Sensing and Navigation in Turbulent Environments.” Annual Review of Condensed Matter Physics 13 (1): 191–213. 10.1146/annurev-conmatphys-031720-032754.

Reisert, Johannes, and Hugh R. Matthews. 2001. “Responses to Prolonged Odour Stimulation in Frog Olfactory Receptor Cells.” The Journal of Physiology 534 (1): 179–91. 10.1111/j.1469-7793.2001.t01-1-00179.x.

Rigolli, Nicola, Nicodemo Magnoli, Lorenzo Rosasco, and Agnese Seminara. 2022. “Learning to Predict Target Location with Turbulent Odor Plumes.” eLife 11 (August): e72196. 10.7554/eLife.72196.

Sirotin, Yevgeniy B., Roman Shusterman, and Dmitry Rinberg. 2015. “Neural Coding of Perceived Odor Intensity.” Eneuro 2 (6): ENEURO.0083-15.2015. 10.1523/ENEURO.0083-15.2015.

Storace, Douglas A., and Lawrence B. Cohen. 2021. “The Mammalian Olfactory Bulb Contributes to the Adaptation of Odor Responses: A Second Perceptual Computation Carried Out by the Bulb.” Eneuro 8 (5): ENEURO.0322-21.2021. 10.1523/ENEURO.0322-21.2021.

Stuck, B. A., V. Fadel, T. Hummel, and J. U. Sommer. 2014. “Subjective Olfactory Desensitization and Recovery in Humans.” Chemical Senses 39 (2): 151–57. 10.1093/chemse/bjt064.

Subramanian, Narayan, Lee Min Leong, Paria Salemi Mokri Boukani, and Douglas A. Storace. 2025. “Recent Odor Experience Selectively Modulates Olfactory Sensitivity across the Glomerular Output in the Mouse Olfactory Bulb.” Chemical Senses 50 (January): bjae045. 10.1093/chemse/bjae045.

Verhagen, Justus V., Daniel W. Wesson, Theoden I. Netoff, John A. White, and Matt Wachowiak. 2007. “Sniffing Controls an Adaptive Filter of Sensory Input to the Olfactory Bulb.” Nature Neuroscience 10 (5): 631–39. 10.1038/nn1892.

Wachowiak, Matt, John P. McGann, Philip M. Heyward, Zuoyi Shao, Adam C. Puche, and Michael T. Shipley. 2005. “Inhibition of Olfactory Receptor Neuron Input to Olfactory Bulb Glomeruli Mediated by Suppression of Presynaptic Calcium Influx.” Journal of Neurophysiology 94 (4): 2700–2712. 10.1152/jn.00286.2005.

Wilson, Donald A. 1998. “Habituation of Odor Responses in the Rat Anterior Piriform Cortex.” Journal of Neurophysiology 79 (3): 1425–40. 10.1152/jn.1998.79.3.1425.

Wilson, Donald A. 2000. “Odor Specificity of Habituation in the Rat Anterior Piriform Cortex.” Journal of Neurophysiology 83 (1): 139–45. 10.1152/jn.2000.83.1.139.

